# SERCA-linked sarcoplasmic reticulum temperature oscillations amplify coupled-clock pacemaking in sinoatrial node cells

**DOI:** 10.64898/2026.12.01.770614

**Authors:** Evgeny Kobrinsky, Akihiro Okamura, Isabella K. He, Edward G. Lakatta, Victor A. Maltsev

## Abstract

Sarcoplasmic/endoplasmic reticulum calcium-ATPase (SERCA) is a central component of the coupled-clock mechanism that drives spontaneous activity in sinoatrial node (SAN) pacemaker cells. Classical coupled-clock theory emphasizes electrochemical interactions between the intracellular calcium clock and the membrane-voltage clock, including voltage-gated calcium entry, local calcium releases, sodium/calcium exchanger, and other voltage- and calcium-dependent ion channels and transporters. Because SERCA also dissipates some ATP hydrolysis energy as heat, we tested experimentally whether SERCA activity generates sarcoplasmic reticulum (SR)-linked temperature oscillations linked to calcium cycling and further tested numerically whether these oscillations can provide an additional thermal signaling pathway within the pacemaker system. Using the SR-targeted fluorescent temperature probe ERthermAC together with Fluo-4 calcium imaging, we detected SR-linked temperature oscillations in isolated rabbit SAN cells with an amplitude of 0.7±0.2 °C (n=11). These oscillations were inversely associated with action-potential (AP)-induced cytosolic calcium transients, with temperature rising during the diastolic phase. Pharmacological inhibition of SERCA with thapsigargin or cyclopiazonic acid attenuated the oscillatory thermal signal from 0.8±0.2 to 0.5±0.2 °C (n=5, p< 0.01) and reduced basal SR-linked temperature, supporting the idea that SERCA activity is a major contributor to the measured thermal signal. Patch clamp recordings revealed substantial cell-to-cell variations in temperature sensitivity of L-type calcium current in SAN cells (n=5). Our experimentally measured SR-linked temperature oscillations and Q_10_-dependent coupled-clock components were incorporated into a numerical SAN-cell model. The model simulations predicted temperature-dependent amplification of action-potential ignition during diastolic depolarization resulting in acceleration of AP firing, especially at low firing rates, with thermal modulation permitting firing in parameter regimes non-firing in control during the observation window. Together, these experimental observations and model predictions support SERCA-linked thermal signaling as a novel candidate pathway for beat-to-beat clock coupling in SAN pacemaking.

**STATEMENT OF SIGNIFICANCE:** Sinoatrial-node pacemaker cells generate heart rhythm through coupled membrane-voltage and intracellular calcium clocks. Coupling has traditionally been viewed as electrochemical, mediated by voltage- and calcium-dependent ion channels and transporters. Using a sarcoplasmic reticulum (SR)-targeted fluorescent thermometer, we observed SR-linked temperature oscillations during spontaneous pacemaking in rabbit SAN cells. These oscillations were inversely associated with calcium transients, rising during diastole, and SERCA inhibition attenuated these signals. A temperature-sensitive cell model predicted that SR-linked thermal oscillations amplify action-potential ignition, especially through L-type calcium current, increasing low-rate firing and permitting firing in control-non-firing conditions during the observation window. These results suggest that, in addition to voltage and calcium, intracellular heat production is a dynamic regulatory signal that couples intracellular and membrane oscillators.

## INTRODUCTION

The sinoatrial node (SAN) is the primary pacemaker of the mammalian heart. At the single-cell level, SAN automaticity is generated by a coupled-clock system consisting of a surface-membrane voltage clock and an intracellular calcium clock (1). In the established formulation of this mechanism, clock coupling is mediated by electrochemical feedback. In short, the sarcoplasmic reticulum (SR) generates calcium oscillations in the form of spontaneous periodic, partially synchronized local calcium releases (LCRs) that in turn activate sodium/calcium exchanger (NCX) current (I_NCX_) that accelerates diastolic depolarization, activating near-threshold L-type calcium channels, especially Cav1.3 type. Calcium entry via these channels activates more LCRs (2) creating positive feedback (known as “the action-potential (AP) ignition process” (3)). Thus, the two clocks are conventionally viewed as electrochemically linked through ion channels and transporters.

Here we tested a hypothesis that the calcium clock also modulates membrane potential through an entirely non-electrochemical mechanism, i.e. rhythmic, beat-locked, localized intracellular heat production. SERCA is well positioned to generate such a signal: by pumping cytosolic calcium back into the SR, SERCA controls SR calcium refilling, local calcium release timing, and recovery of the calcium clock. SERCA is also a molecular machine that dissipates chemical energy from ATP hydrolysis as heat. The fraction of ATP energy converted into calcium transport versus heat depends on coupling between ATP hydrolysis and net calcium transport (4,5).

Heat dissipation per transported calcium can increase when net transport is partially uncoupled from ATP hydrolysis. SERCA-dependent thermogenesis has been studied extensively in skeletal muscle and nonshivering thermogenesis (6–8), and single-cell studies have linked calcium-ATPase activity to local thermal signals (9–11). Recent in vivo skeletal-muscle measurements further support substantial heat production during the relaxation phase of a contraction-relaxation cycle and sensitivity of that heat to SERCA inhibition (12).

Fluorescent thermometry permits measurement of temperature-sensitive fluorescence in defined intracellular compartments. ERthermAC, a BODIPY-based fluorescent thermometer targeted to the SR/ER, has been used to visualize temperature-associated fluorescence changes near the ER in living cells. This remarkably photostable dye was synthesized by removing the alpha-chlorine from ER thermo yellow dye (10,13). Previous studies in HeLa cells showed that calcium dynamics can be modulated by subtle temperature changes and that SERCA inhibition can suppress calcium-associated thermogenesis (9,14). Single-cell thermal mapping studies have reported spatially heterogeneous temperature signals near intracellular structures such as the ER/SR and mitochondria (13,15). These observations remain actively debated because heat-diffusion arguments imply that large, sustained intracellular gradients are difficult to maintain in small cells (16,17). This controversy makes it particularly important to distinguish a steady-state spatial gradient from a dynamic, phase-locked fluorescence signal and to avoid inferring nanoscale heat localization from a compartment-targeted probe alone.

SAN cells are a relevant system in which to test for dynamic SR-linked thermal signals. SERCA-mediated calcium uptake and SR refilling vary during each pacemaker cycle. If heat production or dissipation linked to SERCA also varies rhythmically, the SR-associated thermal signal should oscillate and could act on temperature-sensitive components of the coupled-clock system. L-type calcium current (I_CaL_) is a critical contributor to SAN diastolic depolarization and action-potential initiation. HCN4, a major contributor to pacemaker current, has also been identified as an important heat-sensitive determinant of heart-rate responses to externally imposed temperature changes (18). Externally imposed bulk temperature changes affecting ion channels and transporters, however, differ from an endogenous signal that is phase-locked to each pacemaker cycle.

To test our hypothesis, we combined ERthermAC thermometry with Fluo-4 calcium imaging in isolated rabbit SAN cells. This allowed us to simultaneously measure thermal and calcium signals and assess their phase relations. We also tested effects of SERCA inhibition and beta-adrenergic stimulation on SAN cell thermal oscillations and obtained further insights using a modified Maltsev-Lakatta coupled-clock model (19) with inclusion of thermal signals measured experimentally.

## MATERIALS AND METHODS

### Rabbit SAN cell isolation

SAN cells were isolated from male New Zealand White rabbits as previously described (20). Experimental protocols were approved by the Animal Care and Use Committee of the National Institutes of Health in accordance with NIH guidelines for the care and use of animals (protocol #457-LCS-2027). Rabbits weighing 2.8-3.2 kg were anesthetized with sodium pentobarbital (50-90 mg/kg). The heart was rapidly removed and placed in solution containing (in mM): 130 NaCl, 24 NaHCO_3_, 1.2 NaH_2_PO_4_, 1.0 MgCl_2_, 1.8 CaCl_2_, 4.0 KCl, and 5.6 glucose, equilibrated with 95% O2/5% CO2 (pH 7.4 at 35°C). The SAN region was cut perpendicular to the crista terminalis into strips approximately 1.0 mm wide. The final SAN preparation, consisting of SAN strips attached to a small portion of crista terminalis, was washed twice in nominally calcium-free solution containing (in mM): 140 NaCl, 5.4 KCl, 0.5 MgCl_2_, 0.33 NaH2PO4, 5 HEPES, and 5.5 glucose (pH 6.9). Tissue was then incubated on a shaker at 35°C for 30 min in the same solution supplemented with elastase type IV (0.6 mg/mL; Sigma), collagenase type 2 (0.8 mg/mL; Worthington), protease XIV (0.12 mg/mL; Sigma), and 0.1% bovine serum albumin (Sigma). The tissue was transferred to modified Kraftbruhe solution containing (in mM): 70 potassium glutamate, 30 KCl, 10 KH2PO4, 1 MgCl_2_, 20 taurine, 10 glucose, 0.3 EGTA, and 10 HEPES (pH 7.4 with KOH), and kept at 4°C for 1 h in Kraftbruhe solution containing 50 mg/mL polyvinylpyrrolidone (Sigma). Cells were dispersed by gentle pipetting and stored at 4°C until use.

### L-type calcium current recordings

L-type calcium current (I_CaL_) was measured in whole-cell configuration using an Axopatch-200B amplifier (Axon Instruments) at 34, 36, 38, and 40°C. Regularly beating isolated SAN cells were selected before recording. The bath solution contained (in mM): 140 NaCl, 5.4 KCl, 5 HEPES, 2 MgCl_2_, and 1.8 CaCl_2_, adjusted to pH 7.3 with NaOH. Patch pipettes had resistances of 2-3 MOhm and were filled with solution containing (in mM): 130 CsCl, 20 Tetraethylammonium-Cl, 10 HEPES, 5 MgATP, 10 EGTA, adjusted to pH 7.2 with CsOH. This results in the free calcium concentration in this pipette solution of approximately 100 nM, which closely mimics physiological resting (diastolic) intracellular calcium levels. Series resistance was electronically compensated to the maximal stable level before the onset of positive-feedback oscillations. Cell capacitance was measured by applying a ramp from -60 to -80 mV at 10 V/s and measuring the resulting capacitive current at the end of the ramp, as described previously (21). Currents were normalized to cell capacitance and expressed as pA/pF. I_CaL_ was recorded via 300-ms depolarizing voltage-clamp pulses applied from a holding potential of -50 mV in 5-mV increments from -50 to +40 mV. Current-voltage relationships were constructed at each temperature by plotting the normalized peak current vs. respective pulse voltage. Temperature sensitivity over 36–38°C was calculated from paired measurements using

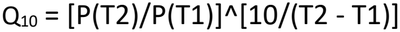

where P(T1) and P(T2) are the magnitudes of the maximum peak current in the respective current-voltage relationships obtained at temperatures T1 and T2 (Table S1). Full-range Q_10_ values were obtained by fitting the natural logarithm of current magnitude against temperature using all four measurements, as detailed in Table S1.

### Confocal imaging of SR-linked temperature and cytosolic calcium

Freshly isolated SAN cells were incubated for 30 min at room temperature with ERthermAC (250 nM; SCT057, LOT 4030133, Millipore Sigma) and/or Fluo-4 AM (5 µM; Thermo Fisher). After loading, cells were washed with fresh prewarmed imaging solution. Imaging experiments were performed in solution containing (in mM): 137 NaCl, 4.9 KCl, 1.0 CaCl_2_, 1.0 MgCl_2_, 1.2 NaH_2_PO_4_, 20 HEPES, and 15 glucose, adjusted to pH 7.2.

Cells were imaged using a Zeiss LSM 980 confocal microscope with Airyscan and a 63x/1.4 oil-immersion objective. Experiments were performed at 37°C in a temperature-controlled chamber with environmental control. Fluo-4 was excited at 488 nm and ERthermAC at 561 nm using a 488/561 beam splitter. Laser power did not exceed 2% and was typically 0.2%. Emission was collected at 500-555 nm for Fluo-4 and 588-668 nm for ERthermAC to minimize spectral overlap (10). Single-label controls were used to avoid bleed-through. Frame-sequence imaging was performed with reported frame times of 150-900 ms, pixel time of 0.25-1.0 μs, without frame averaging; image size was typically 1024 x 1024 pixels. Acquisition rate was determined by the signal intensity and the contraction frequency.

### ERthermAC calibration and conversion to temperature

ERthermAC fluorescence was calibrated using a temperature-controlled Cytation 5 imaging reader (BioTek). ERthermAC (10 µM) in HEPES solution was loaded into 96-well plates, and fluorescence intensity was measured at 530-nm excitation and 580-nm emission during repeated temperature steps from 28 to 40°C. Fluorescence was normalized to the value at 28°C and plotted against temperature. The relationship was approximately linear over the tested range, with fluorescence decreasing by 3.95% per 1.0°C increase in temperature. This is similar to prior calibrations of ERthermAC (4.76% per 1.0°C) (13) in fixed WT-1 cells and ER Thermo Yellow (3.90% per 1.0°C) (10) in live HeLa cells, for recordings made at temperatures close to 37°C by confocal microscopy. We obtained similar values in fixed HEK cells, in which raising the temperature from 28°C to 38°C changed intensity by 43.8±4.1% (n=3; 4.38% per 1.0°C), and in live HeLa cells, in which raising the temperature from 33°C to 38°C changed intensity by 18.0±7.7% (n=4; 3.60% per 1.0°C). ERthermAC fluorescence changes were converted to temperature changes using

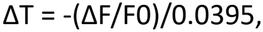

where ΔT is expressed in °C and F0 denotes the fluorescence reference used for normalization. Cellular ΔT values are temperature estimates based on this calibration. With this sign convention, a decrease in ERthermAC fluorescence corresponds to warming, whereas an increase corresponds to cooling.

### Image processing and analysis of temperature oscillations

ERthermAC and Fluo-4 time series were analyzed after background subtraction. Calcium signals were quantified in a single region of interest (ROI) per cell, encompassing the whole cytoplasm excluding the nucleus and SR. The SR-linked temperature signal was analyzed as one SR ROI per cell where possible; when multiple SR ROIs were analyzed, their values were averaged to obtain one value per cell. Temperature-oscillation amplitude was measured as peak-to-trough ΔT during spontaneous activity. For before-and-after drug recordings, the same cell and SR region were analyzed. Calcium and temperature signals were recorded simultaneously, and their association was quantified by the zero-lag cross-correlation coefficient (see Statistical analysis). ImageJ was used for image processing.

### Pharmacological perturbations

SERCA-dependent thermal signals were tested with thapsigargin (1 µM) and cyclopiazonic acid (CPA; 5 µM). Mitochondrial function was perturbed with FCCP (1 µM). Beta-adrenergic stimulation was induced with isoproterenol (1 µM). Time-matched vehicle recordings were performed in parallel. For each drug, changes in ERthermAC fluorescence were converted to ΔT using the calibration above. All substances were obtained from Sigma Chemical Co.

### Numerical model simulations

#### Numerical model source and scope

Numerical simulations used the original Delphi implementation of the 29-state Maltsev-Lakatta rabbit central SAN-cell coupled-clock model (19), modified to apply an acute, beat-synchronous temperature increase to key membrane-clock and calcium-clock parameters.

#### SERCA-linked temperature driver

The unmodified model parameter set in the original model was treated as the reference state at a nominal baseline temperature of 37.0°C. At the reference temperature, SERCA uptake flux was calculated as

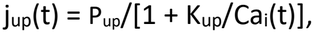

where P_up_ is the maximal uptake parameter, Kup is the half-saturation calcium concentration, and Cai is cytosolic calcium. During integration of the adopted model with temperature dependency, the uptake expression included the SERCA temperature factor Q_10,SERCA_^[ΔT(t)/10], where ΔT(t) is instantaneous deviation from the reference temperature. In the primary dynamic protocol, the resulting temperature-scaled uptake flux defined an inverse phenomenological heat driver H(t):

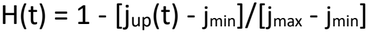

Thus, the heat driver was close to 1 when j_up_ approached its minimum value and close to 0 when j_up_ reached its maximum value. The imposed dynamic temperature change (increment) in further simulations was set proportionally to H(t):

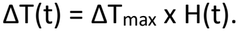

The scaling amplitude ΔT_max_ was set to 0.7°C, yielding a nominal 0–0.7°C excursion at periodic steady state. This inverse mapping and imposed temperature change were selected to reproduce the experimentally observed diastolic phase of the SR-linked fluorescence signal in line with our major hypothesis that the heat is generated by SERCA futile cycling (as opposed to efficient calcium pumping). The model tested the functional consequences of a j_up_ phase-matched oscillatory temperature waveform with the amplitude measured experimentally.

The normalization bounds were initialized at j_min_ = 0.0023495 mM/ms and j_max_ = 0.0051748 mM/ms, obtained from a separate simulation of steady firing in the original temperature-insensitive Maltsev-Lakatta model. When running temperature-sensitive simulations, at each AP threshold crossing, the extrema measured during the preceding cycle supplied the normalization bounds for the next cycle. This cycle-wise update allows the nominal temperature excursion to become self-consistent with periodic activity, as illustrated in Figure S1A; Figure S1B shows the assigned temperature increment over the same run. Between AP crossings, the most recent bounds were retained.

#### Temperature scaling of model parameters

The temperature extension was lumped: the same algebraic temperature increment was applied to every selected model term. As temperature was set to vary during model integration, each selected temperature-dependent parameter P(t) was calculated at each model integration step using the exponential form of the Q_10_ temperature coefficient equation with a fixed baseline temperature

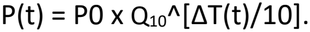

Here, P0 is the parameter value in the original Maltsev-Lakatta model, Q_10_ is its respective Q_10_ factor and ΔT(t) = T-37 is the temperature deviation from 37°C at the model integration time t. Table S2 lists all Q_10_ values used in our study together with the respective model parameter and literature reference. I_CaL_ was calculated using Q_10_ values measured in the present study. Ryanodine receptor (RyR) release was not temperature-scaled (Q_10_ = 1.0), a modeling approximation motivated by calcium-spark data indicating relatively weak temperature sensitivity above approximately 25°C (22). A recent pilot computational study proposed temperature-independent proton tunneling at the RyR calcium-binding site (preprint, (23)). I_Kr_ temperature dependence was represented with Q_10_ = 1.4 for fully activated conductance and separate Q_10_ values of 2.1, 1.7, 2.5, and 2.6 for activation, deactivation, inactivation, and recovery from inactivation, respectively (24). For each Hodgkin-Huxley gate satisfying dx/dt = (x_inf_ -x)/tau, temperature scaled the relaxation time constant as tau_T = tau/Q_10_^[ΔT(t)/10], with Q_10_ chosen by the direction of gate relaxation. For paF and paS (describing I_Kr_ kinetics), increasing gates used the activation Q_10_ and decreasing gates the deactivation Q_10_; for pi, decreasing availability used the inactivation Q_10_ and increasing availability the recovery Q_10_. The original voltage-dependent steady-state curves were retained. This phenomenological approximation uses protocol-dependent hERG temperature coefficients (25).

#### Numerical integration and cycle length measurement

Our model integration algorithm used a fixed-step sequential explicit Euler scheme with a 0.01-ms time step and 15 s simulation duration unless otherwise specified (we also performed longer simulations in parameter ranges near transitions from non-firing to firing regimes). Initial values for all state variables in our simulations were set according to the original model publication (Table 1 in (19)). For the 15-s analyses, mean cycle length was calculated from complete intervals between upward 0-mV crossings whose two endpoints both lay within the 10–15-s window. Crossing counts and terminal silence were reported separately: zero late crossings denoted finite-window non-firing, whereas one late crossing without a complete interval left interval-based cycle length and firing rate undefined. Matched constant-temperature comparisons used the actual assigned-temperature mean over the last complete firing interval wholly within 10–15 s, with each receiver restarted from the original initial values. Because the 0.7°C scale was measured in oscillating cells, donors without a complete calibration-window interval were excluded from matched comparisons. These comparisons tested how firing simulations were affected when the dynamic temperature input was replaced by its last-complete-interval mean. Figure S1A shows the uptake extrema retained for cycle-wise normalization in a representative 15-s firing simulation of the temperature-sensitive model, and Figure S1B shows the assigned temperature increment throughout the same run. For the current native validation and replay, a representative 15-s dynamic simulation took about 1 s on one available logical processor of an Intel Core Ultra 7 270K Plus system. Our computer program Graphical User Interface (GUI) is shown and explained in Figure S2.

### Statistical analysis

Data are reported as mean±SD unless otherwise stated. Paired comparisons were used when measurements were obtained from the same cell before and after intervention. Unpaired comparisons were used for independent cell groups. Multiple-group comparisons were analyzed by one-way ANOVA followed by an appropriate post hoc test when justified. Differences were considered statistically significant at p < 0.05. At least 3 rabbits were used for each experimental group. Cross-correlation analyses were performed using Clampfit software (Molecular Devices, USA), with ‘Series 1’ representing cytosolic calcium and ‘Series 2’ representing SR-linked temperature at zero time lag.

## RESULTS

### ERthermAC reports SR-linked temperature changes in rabbit SAN cells

We used the BODIPY-based SR/ER-targeted fluorescent temperature probe ERthermAC to monitor SR-linked temperature changes in isolated rabbit SAN cells. ERthermAC labeled a reticular intracellular network consistent with SR localization and permitted simultaneous imaging with Fluo-4 when spectrally separated detection channels were used (Figure 1A). Calibration showed that normalized ERthermAC fluorescence decreased linearly with increasing temperature, with a slope of 3.95% per 1.0°C (Figure 1B). Therefore, decreases in ERthermAC fluorescence were interpreted as warming and increases in fluorescence as cooling. Previous characterization of ER Thermo Yellow showed that its fluorescence is relatively insensitive to changes in ER morphology, calcium concentration, and pH under the tested conditions (10). In our experiments, single-label controls and separated emission windows were used to minimize optical crosstalk between ERthermAC and Fluo-4.

**Figure 1.**
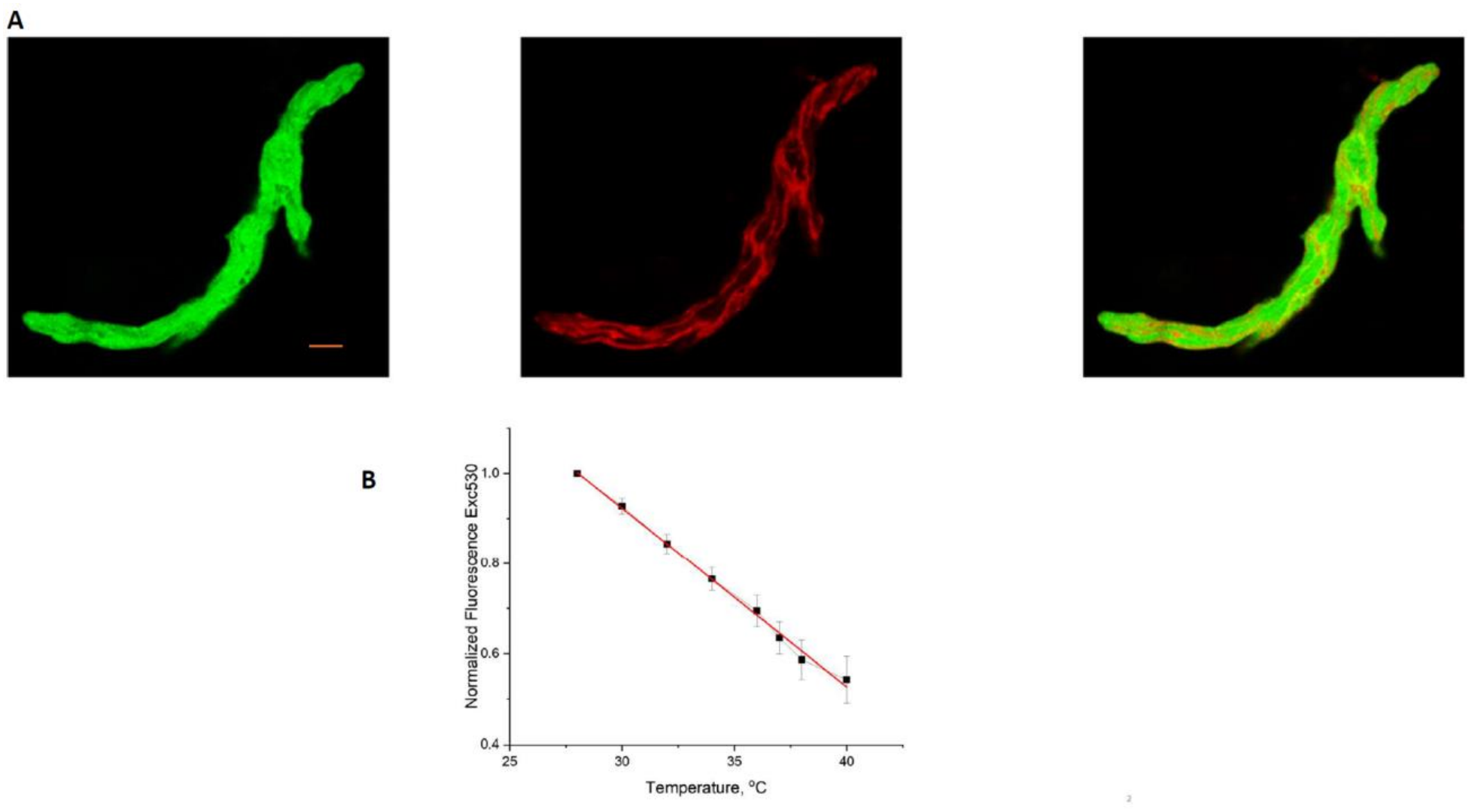
SR-linked fluorescence thermometry in rabbit SAN cells. (A) Representative confocal images of intracellular calcium measured with Fluo-4 (green) and SR-linked temperature measured with ERthermAC (red) in a representative isolated rabbit SAN cell. Scale bar, 5 µm. (B) Calibration of normalized ERthermAC fluorescence (F/F0) as a function of temperature. Fluorescence decreased linearly with increasing temperature, with a sensitivity of 3.95% per 1.0°C. This calibration was used to convert ERthermAC fluorescence changes into temperature changes using Δ T = -(Δ F/F0)/0.0395.

### SR-linked temperature-associated fluorescence oscillates during spontaneous SAN-cell activity

We next tested whether SR-linked temperature oscillates during spontaneous pacemaker activity. Isolated rabbit SAN cells were imaged at 37 °C in a temperature-controlled confocal chamber while ERthermAC and Fluo-4 signals were recorded simultaneously. Spontaneously contracting SAN cells exhibited rhythmic cytosolic calcium transients and concurrent SR-linked temperature oscillations (Figure 2). The temperature oscillation amplitude was 0.7±0.2 °C (n=11 cells). The thermal signal was phase-shifted (counterphase) relative to cytosolic calcium transients, with a zero-lag cross-correlation coefficient of -0.71±0.26 (n=11): SR-linked temperature rose during the relaxation/diastolic phase, when cytosolic calcium was declining and SR calcium uptake was expected to be active, consistent with the idea of beat-to-beat locked oscillations of heat production activated by cytosolic calcium decline.

**Figure 2.**
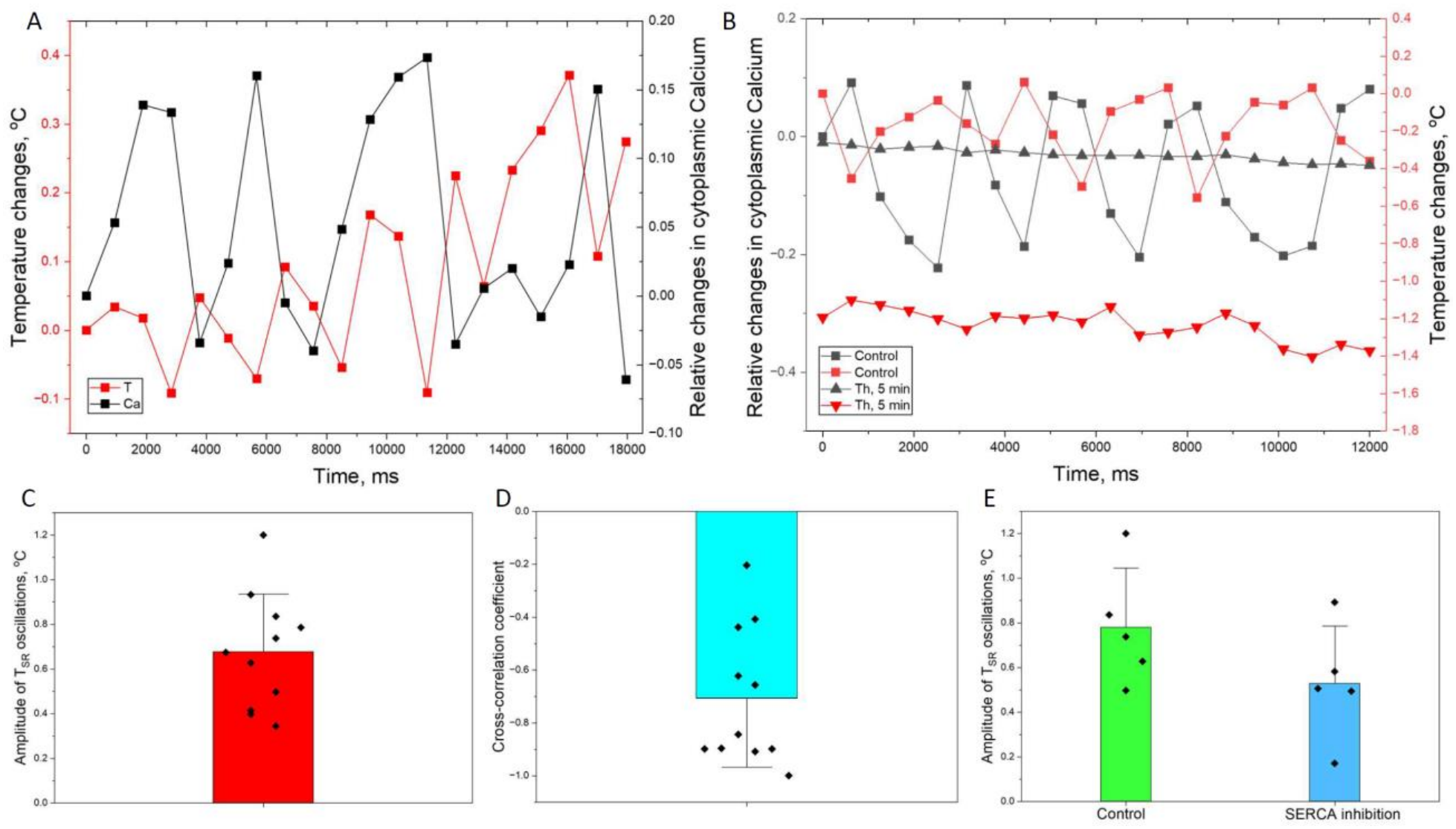
SR-linked temperature oscillates during spontaneous pacemaking and is attenuated by SERCA inhibition. (A, B) Simultaneous recordings of cytosolic calcium and SR-linked temperature in spontaneously beating rabbit SAN cells at 37°C in control and in the presence of the SERCA inhibitor thapsigargin (Th). (C) SR-linked temperature oscillations had an amplitude of 0.7±0.2°C (n=11 cells). (D) SR-linked temperature and cytosolic calcium traces were negatively correlated at zero lag (r = -0.71±0.26;n=11), with ERthermAC-inferred warming during the diastolic portion of the sampled calcium signal. (E) SERCA inhibition with thapsigargin or CPA attenuated SR-linked temperature oscillation amplitude from 0.8± 0.2 to 0.5± 0.2 °C (n=5, p < 0.01, paired t-test).

### SERCA inhibition attenuates SR-linked temperature oscillations

To test whether SERCA contributes to the oscillatory thermal signal, SAN cells were exposed to SERCA inhibitors. In paired recordings (Figure 2B), thapsigargin or CPA reduced the amplitude of the SR-linked temperature oscillations from 0.8±0.2 to 0.5±0.2°C (n=5 cells, p < 0.01; Figure 2E). This attenuation is consistent with a SERCA-associated contribution to the oscillatory temperature signal.

### SERCA inhibition decreases SR-linked temperature

We also examined whether SERCA inhibition affects the basal SR-linked thermal signal. Thapsigargin (1 µM) decreased SR-linked temperature by 1.2±0.8 °C, whereas time-matched control cells changed by -0.05±0.56 °C (n=6, p < 0.05; Figure 3). CPA (5 µM) produced a similar decrease in SR-linked temperature of 1.3±0.5 °C, compared with 0.2±0.3 °C in control cells (n=5, p < 0.01; Figure 3). Thus, two structurally distinct SERCA inhibitors decreased the mean SR-linked thermal signal, consistent with a SERCA-associated component of the SR-linked thermal signal in SAN cells. Similar SERCA-dependent heat production has been reported in single HeLa cells and in skeletal muscle during the relaxation phase (9,12).

**Figure 3.**
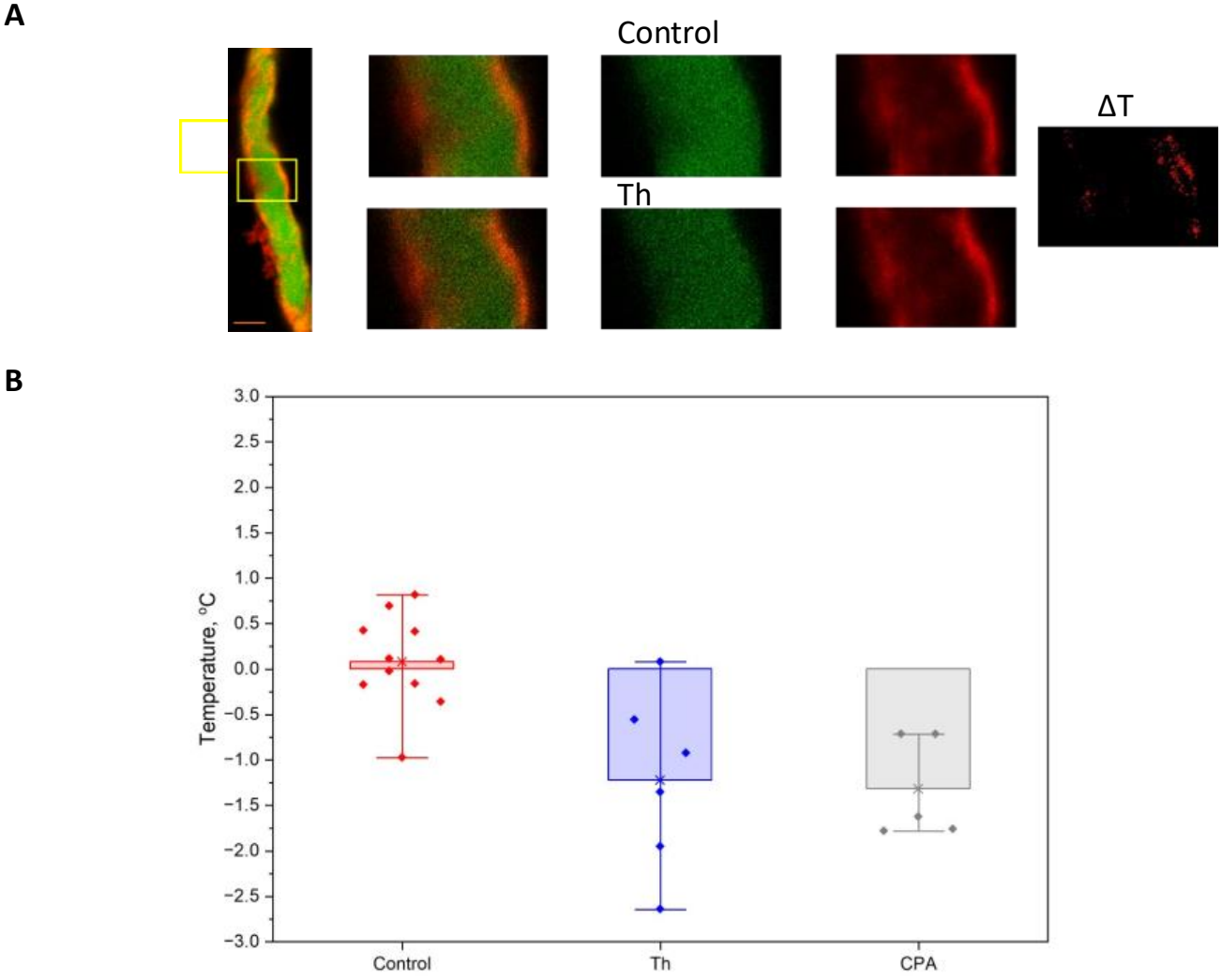
SERCA inhibition decreases basal SR-linked temperature in SAN cells. (A) Representative images showing Fluo-4 calcium signal and ERthermAC SR-linked temperature signal before and 5 min after thapsigargin (Th, 1 µM) in a SAN cell (*green*, cytosolic calcium; red, SR-link*ed* temperature). The magnified area indicated by the square is presented as three images: (*left*) overlay of intracellular calcium and SR temperature signals (*green, red*), (*center*) intracellular calcium (*green*), (*right*) SR temperature. Scale bar, 6 µm. Control (*upper panel*), Thapsigargin (Th) 5 min (*lower panel*). SR temperature changes (ΔT) by Th (*right*) : ΔF/F_0_ = 0.025 (corresponding to -0.65° C ) (average value of ΔT in SR from the left side of the area inside the yellow box); ΔF/F_0_ = 0.06 (corresponding to -1.5° C) (average value of ΔT in SR from the right side of the area inside the yellow box). (B) Summary of SR-linked temperature change after SERCA inhibition. Thapsigargin decreased SR-linked temperature by 1.2±0.8 °C compared with -0.05±0.56 °C in time-matched control cells (n=6, p < 0.05). CPA (5 µM) decreased SR-linked temperature by 1.3±0.5 °C compared with 0.2±0.3 °C in control cells (n=5, p < 0.01).

### Mitochondrial uncoupling produces a large SR-linked response under stress conditions

Because mitochondria are located near the SR and can generate heat, we tested whether SR-targeted ERthermAC responds to mitochondrial energetic perturbation. Application of the mitochondrial uncoupler FCCP (1 µM) increased mean SR-linked temperature by 2.0±0.6 °C after 1 min and 2.5±0.9 °C after 5 min (n=3; Figure 4A,B). In cells that retained initial morphology at 10 min, the temperature increase reached 3.0±0.7 °C. Time-matched control recordings showed little change over the same interval (0.01±0.1 °C, n=3). These observations demonstrate that SR-targeted ERthermAC undergoes a pronounced response during mitochondrial uncoupling, suggesting potential thermal or metabolic crosstalk between mitochondria and the SR.

**Figure 4.**
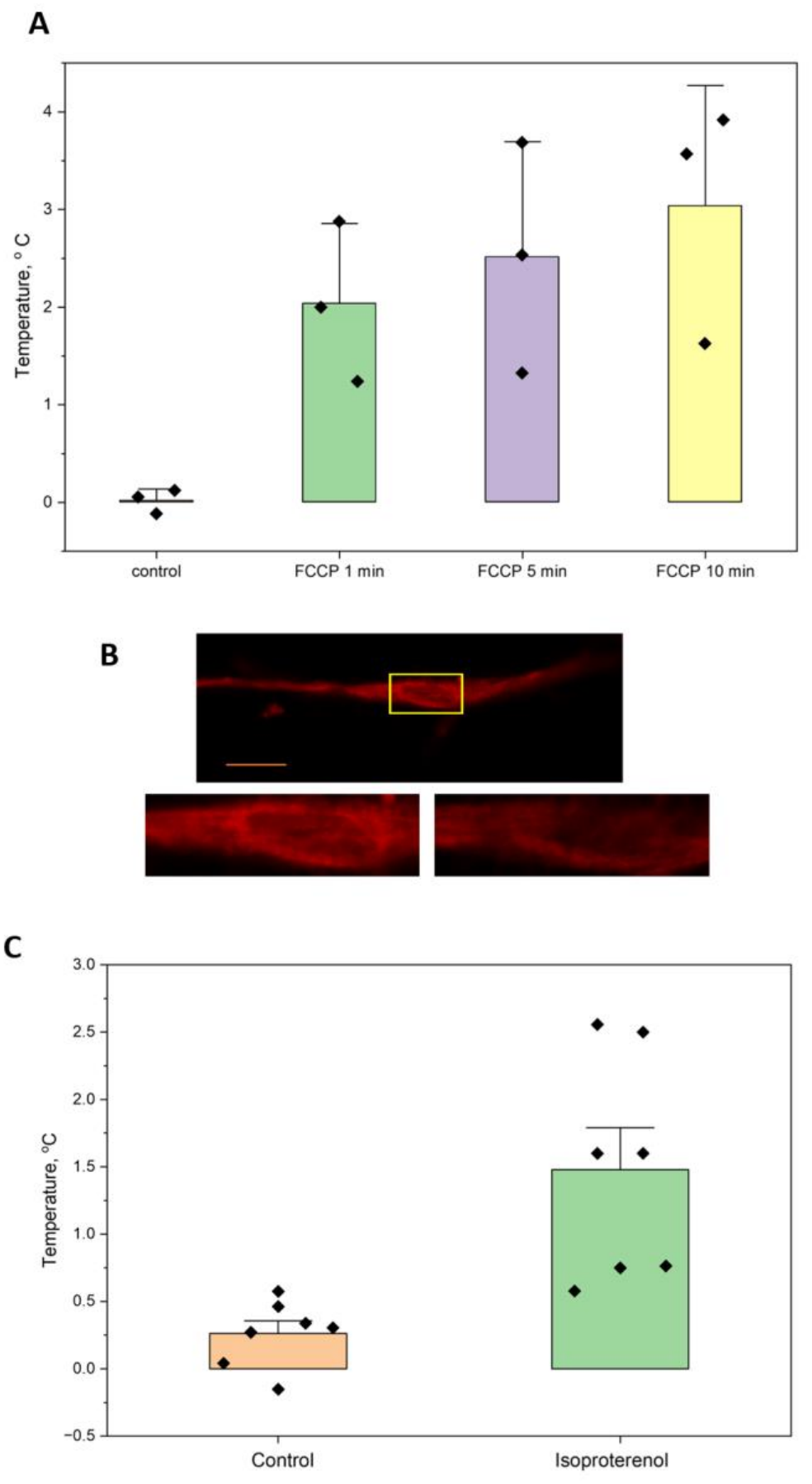
Further pharmacological characterization of thermal signaling. (A) Mitochondrial uncoupling produces a large SR-linked thermal probe response under stress conditions. FCCP (1 µM) increased mean ERthermAC-derived SR-linked temperature by 2.0±0.6 °C after 1 min, 2.5±0.9 °C after 5 min, and 3.0±0.7 °C after 10 min in cells that remained analyzable (n=3). Time-matched control recordings showed little change (0.01±0.1 °C, n=3). (B) Representative ERthermAC image showing decreased fluorescence after FCCP, corresponding to increased SR-linked temperature. Example ΔF/F0 = -0.16 corresponds to approximately +4.0°C. Scale bar, 20 µm. (C) Isoproterenol increases SR-linked temperature in SAN cells. Isoproterenol (Iso, 1 µM) increased SR-linked temperature by 1.5±0.3 °C, compared with 0.25±0.3 °C in time-matched control cells (mean±SEM;n=7, p < 0.01, paired t-test), measured on average independent of cycle phase. This increase is consistent with enhanced SERCA activity and increased metabolic demand during beta-adrenergic stimulation.

### Beta-adrenergic stimulation increases SR-linked temperature

Beta-adrenergic stimulation accelerates SAN pacemaker activity and increases the energetic demand of calcium cycling. We tested whether isoproterenol increases the SR-linked thermal signal in SAN cells, independent of cycle phase. Isoproterenol (1 µM) increased mean SR-linked temperature by 1.5±0.3 °C, compared with 0.25±0.3 °C in time-matched control cells (mean±SEM;n=7, p < 0.01; Figure 4C). This increase is consistent with enhanced SERCA activity in the presence of beta-adrenergic stimulation, because cAMP/PKA-dependent phospholamban phosphorylation relieves inhibition of SERCA and accelerates SR calcium uptake. Isoproterenol may also increase mitochondrial respiration to match higher ATP demand, and mitochondria located near the SR could contribute to the measured SR-linked temperature signal. Thus, the isoproterenol-induced thermal response likely reflects increased activity of both SR calcium cycling and cellular energy metabolism.

### Sensitivity of L-type calcium current to temperature substantially varies in rabbit SAN cells

We performed exploratory experiments testing sensitivity of L-type calcium current to temperature. Current-voltage relationships for I_CaL_ were recorded at 34, 36, 38, and 40°C in five SAN cells. An example of the relationships is shown in Figure S3A and representative traces at different temperatures are shown in Figure S3B. Increasing temperature notably increased peak inward I_CaL_ in all cells tested; however, the effect substantially varied from cell to cell (Figure S3C). Based on these data, we estimated respective Q_10_ values in each cell (Table S1) ranging from 1.31 to 4.14 for the full range of temperatures and from 1.24 to 4.57 within 36–38°C relevant to physiological function (used in our numerical modeling). Strong variations of Q_10_ from 1.8 to 3.5 for whole-cell peak I_CaL_ (and maximal macroscopic slope conductance) have been reported in the literature in mammalian cardiomyocytes (26). Our result is also in line with previous reports of a substantial variability of I_CaL_ properties in SAN cells including density ((27) and (21)), molecular composition (Cav1.2 and Cav1.3 (2)) and partial protein phosphorylation in the basal state (28). Thus, we limited our experiments to 5 cells, keeping this result as exploratory (rather than a definitive full-scale investigation). These measurements were important for numerical modeling sensitivity analyses by providing a realistic experimental range of Q_10_ variations.

### Numerical model simulations of SERCA-linked temperature changes

First, we ran the original (temperature-insensitive) Maltsev-Lakatta model to test and set up the inverse mapping described in Methods. The model fired APs with a mean cycle length of 332.55 ms at steady state and generated the temperature increment from SERCA uptake (j_up_), with a nominal scale of 0.7°C (Figure 5A). This derived waveform was in counterphase with j_up_ (Figure 5B), consistent with the phase relationship in our experimental data. The temperature increment, uptake and membrane potential are shown from the same 9–10-s interval of a 15-s simulation at gCaL=0.464 nS/pF and P_up_=12 mM/s. All Q_10_ values were unity, so the assigned temperature did not influence the reference electrical dynamics. Dashed vertical guides mark the displayed temperature peaks during diastolic depolarization (Figure 5A-C).

**Figure 5.**
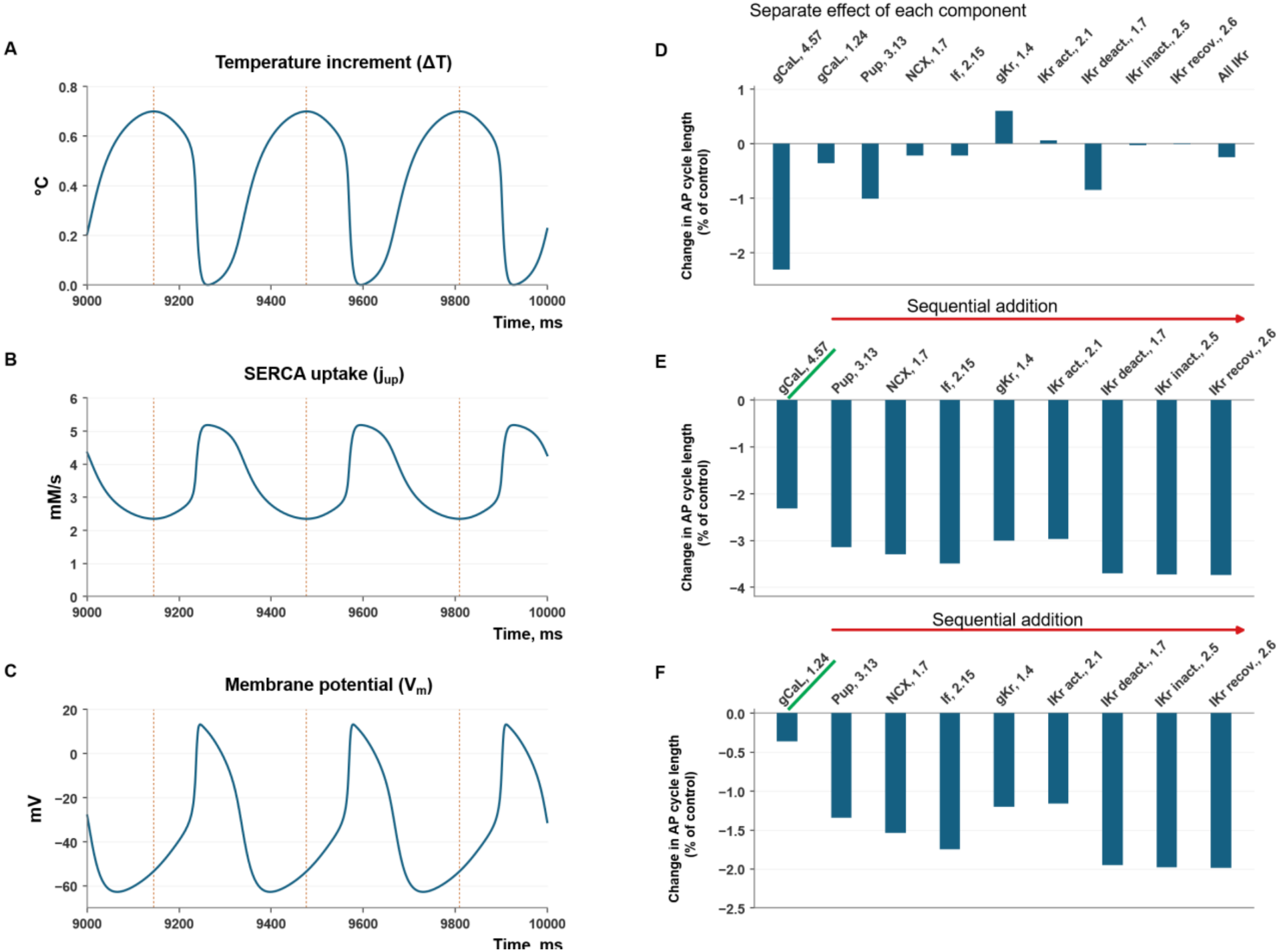
Numerical model simulations of SR-linked thermal effects on the key components of the SAN coupled-clock system. (A-C) Simulations of original (temperature-insensitive) model to test and set up our inverse mapping of our heat driver: calculated temperature increment, SERCA uptake, and membrane potential, respectively, from the same 9–10-s interval of a 15-s simulation at gCaL=0.464 nS/pF and P_up_=12 mM/s. All Q_10_ values were unity, so the assigned temperature did not alter the reference electrical dynamics. Dashed vertical guides mark the displayed temperature peaks during diastolic depolarization. (D) Thermal effects of each component expressed as change in AP cycle length relative to control (%). (E, F) Effects of sequential addition (red arrow) of temperature-sensitive regulation to key components of the system on the action-potential cycle length at various I_CaL_ temperature sensitivities covering the entire range of Q_10_ measured here experimentally: from 1.24 (F, green-underlined label) to 4.57 (E, green-underlined label). Respective Q_10_ values are shown within the labels at each bar on X axis.

Next, we tested how temperature-dependence of each key component of the pacemaker’s coupled-clock system (I_CaL_, SERCA, I_NCX_, I_f , and I_Kr_) influences the cycle length individually (Figure 5D). This was achieved by applying Q_10_ modulation separately to each of the following model parameters: g_CaL_, P_up_, k_NCX_, g_h_, and I_Kr_ conductance and four gating processes. The range of I_CaL_ effect substantially varied from 0.36 to 2.32% of cycle length decrease for Q_10_ of g_CaL_ ranging from 1.24 to 4.57, measured experimentally (Table S1). Effect of SERCA pumping acceleration was also substantial (vs. other components), reducing cycle length by 1.01%. Thermal modulation of SERCA uptake also feeds back onto the uptake-linked temperature waveform. Heat modulation of I_Kr_ conductance (g_Kr_) increased cycle length by 0.6%, while heat-driven acceleration of I_Kr_ deactivation decreased the cycle length by 0.85% with almost no effect of inactivation and recovery from inactivation. Thus, although I_Kr_ is an outward current, the net thermal effect of all its components was a minor acceleration of AP firing (a cycle length decrease by 0.25%). This result is in line with the classical mechanism, known as “potassium decay hypothesis” (29,30) in which I_Kr_ deactivation plays a major role.

We next performed simulations in which we added thermal sensitivity sequentially to the system components in the following order: I_CaL_, SERCA, I_NCX_, I_f, and I_Kr_. In one simulation series, Q_10_ of g_CaL_ was set to its maximum value of 4.57 measured experimentally (Figure 5E, Table S1) and in the other series it was set to 1.24, the minimum value obtained experimentally (Figure 5F). The combined thermal effects of I_CaL_, SERCA, clock coupling via NCX, inward current I_f, and total I_Kr_ decreased the cycle length in both simulation series by 3.73% and 1.99%, respectively. Interestingly, the net effect of these components (working together) was slightly smaller than the respective arithmetic sums of effects measured for the nine individually modulated targets in isolation, 4.01% and 2.05% (based on data in Figure 5D).

Next, we simulated dynamics of key system components for the total effect of all temperature-sensitive components in the model at its steady-state firing and inspected how they changed with respect to the original model without temperature modulation (Figure 6, colored vs. black traces). The orange vertical line marks the peak temperature increment coinciding with minimum SERCA calcium pumping (parameter j_up_). An important result of these simulations was that all tested membrane components (I_CaL_, I_NCX_, I_Kr_, I_f ) and calcium dynamics (Ca_sub_ and j_up_) were amplified and developed earlier during diastolic depolarization, starting with the ignition phase (shown by arrow), reflecting the critical moment in pacemaking when inward I_NCX_ increases sharply during diastolic depolarization (3).

**Figure 6.**
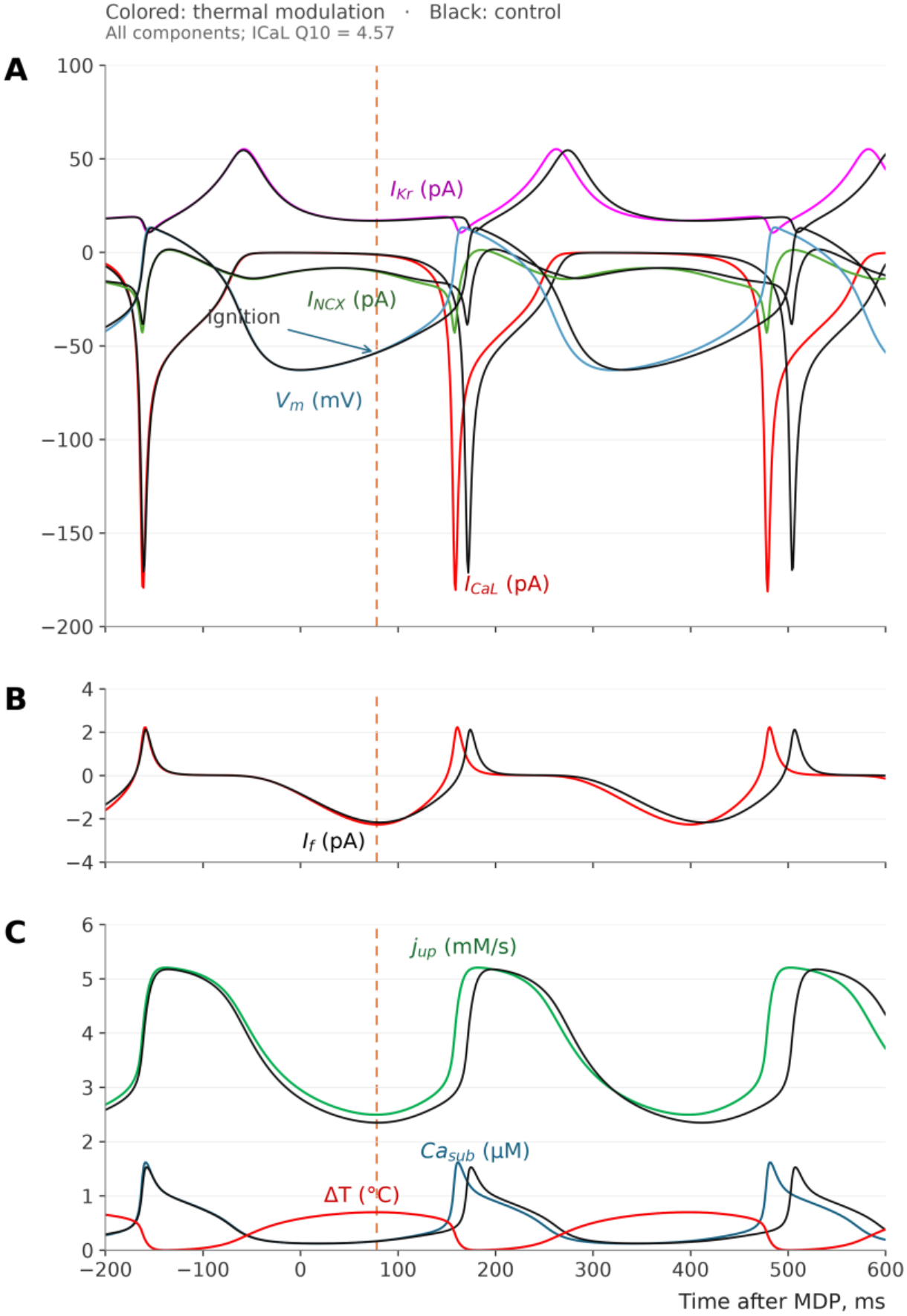
Numerical model simulations of the coupled-clock mechanism of SR-linked thermal effects. (A) dynamics of I_CaL_, I_NCX_, I_Kr_, and V_m_. (B) I_f_. (C) Casub, SERCA uptake j_up_, and the temperature increment ΔT(t). The simulations (colored traces) were performed for the physiologically relevant scenario with all components modulated by temperature with Q_10_ values shown in Table S2 (with Q_10_ of I_CaL_ = 4.57). Black traces in all panels show the result of the respective control simulations without temperature modulation. The dashed orange line marks the first displayed cycle’s sampled maximum temperature increment at 78.02 ms. The ignition arrow is a qualitative annotation of the increase in inward INCX during diastolic depolarization (3). All simulated traces were synchronized at the maximum diastolic potential (time=0) to clearly see and compare the differences relevant to the AP ignition and AP firing.

Transition-region sensitivity analyses of gCaL and P_up_ variations addressed substantial heterogeneity among SAN cells (Figure 7A,B). For example, I_CaL_ density varies by an order of magnitude among SAN cells (21,27), and these cells also differ markedly in their sarcoplasmic reticulum calcium pumping rates due to heterogeneous basal phosphorylation of phospholamban driven by varied intracellular balances of adenylyl cyclase, protein kinase A, and protein phosphatase signaling (28,31,32). The two key parameters in the coupled-clock system g_CaL_ and P_up_ reflecting this heterogeneity were analyzed together with Q_10_ factors. Within the sampled transition regions, thermo-signaling across the Q_10_ range measured for I_CaL_ (blue and red curves) increased AP output and permitted firing in numerical models with no control AP crossings during 30–60 s.

**Figure 7.**
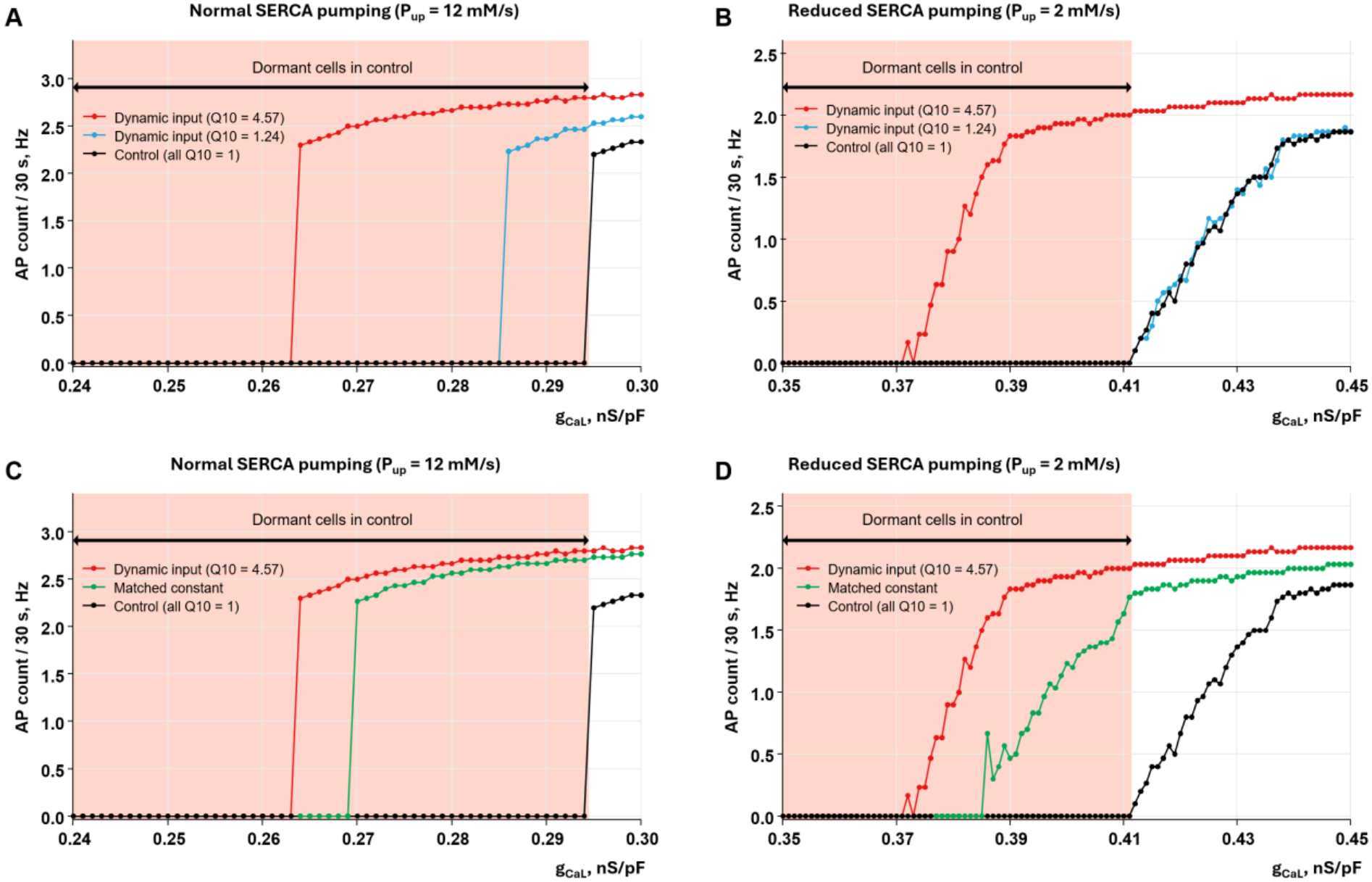
Sensitivity analyses of AP firing rate in cell models with varying I_CaL_ conductance (g_CaL_) and pumping rate (P_up_) with all temperature components engaged. Models were simulated for 60 s with gCaL increments of 0.001 nS/pF: 0.240–0.300 nS/pF at P_up_=12 mM/s and 0.350–0.450 nS/pF at P_up_=2 mM/s. (A,B) Dynamic temperature input at I_CaL_ Q_10_=4.57 (red) or 1.24 (blue), and unmodulated control (black), at P_up_=12 and 2 mM/s, respectively. (C,D) Dynamic input at I_CaL_ Q_10_=4.57 (red), its matched constant input (green), and control (black) at the corresponding P_up_ values. The ordinate is the AP firing rate (Hz) defined as number of upward 0-mV crossings during 30–60 s divided by 30 s. Constant input equals the mean temperature over the last complete firing interval in a donor simulation (with dynamic input) within 10–15 s. Comparisons were performed only for those simulations with dynamic inputs that had at least one complete donor interval wholly within 30–60 s. Shading and double-headed ‘Dormant cells’ arrows identify control conditions with no AP crossings during 30–60 s. All Q_10_ values are given in Table S2.

Finally, we compared the oscillatory waveform with its matched constant-temperature input to assess the effect of phase-locked temperature oscillations on AP output. At gCaL Q_10_=4.57, oscillatory input produced a higher 30–60-s AP-count rate in all sampled comparisons: 37 of 37 at P_up_=12 mM/s and 74 of 74 at P_up_=2 mM/s (Figure 7C,D). Matching required a complete donor firing interval in both 10–15 s and 30–60 s; 51 coordinates without an eligible donor remained undefined. Fifteen eligible constant-temperature receivers had zero late crossings and were retained at zero. We also tested effects of temperature oscillations in simulations of individual components of the system (Figure S4). The component-wise comparisons showed distinct responses to mean and oscillatory input, with larger SERCA-associated cycle-length shortening under the constant input. A coupled-clock interpretation consistent with these model comparisons is that SERCA competes with NCX for calcium during diastole, potentially reducing NCX-linked depolarization, while additional uptake during the calcium transient can increase SR loading and subsequent diastolic release under constant warming. These comparisons identify a component- and Q_10_-dependent modulation of the combined coupled-clock response by the thermal waveform.

## DISCUSSION

This study identified a previously unrecognized thermal dimension of SAN pacemaker regulation. We observed SR-linked temperature oscillations during spontaneous activity in rabbit SAN cells, inversely associated with cytosolic calcium transients. Inhibition of SERCA function attenuated the oscillatory thermal signal and reduced mean SR-linked temperature. Our numerical model simulations predicted that an uptake-linked temperature waveform scaled from the measured excursion can amplify and accelerate action-potential ignition, decrease AP cycle length especially at low firing rates, and permit firing in parameter regimes non-firing in control during the observation window. Together, these findings support a novel concept that SERCA-dependent heat production serves as a dynamic thermobiophysical signal within the coupled-clock system of SAN cells.

The principal conceptual implication of our study is that the calcium clock communicates with the membrane clock through an additional pathway beyond classical electrochemical coupling (Figure 8). Within the coupled-clock paradigm, the intracellular calcium clock and surface membrane-voltage clock interact through voltage- and calcium-dependent ion channels and transporters (1,19). Our numerical model simulations suggested that the calcium clock can also influence the membrane clock through oscillatory thermal feedback. Periodic SERCA activity during calcium recovery generates heat within the SR microenvironment, and that can modulate temperature-sensitive membrane-clock components, including I_CaL_ and potentially other currents (Figures 5-7).

**Figure 8.**
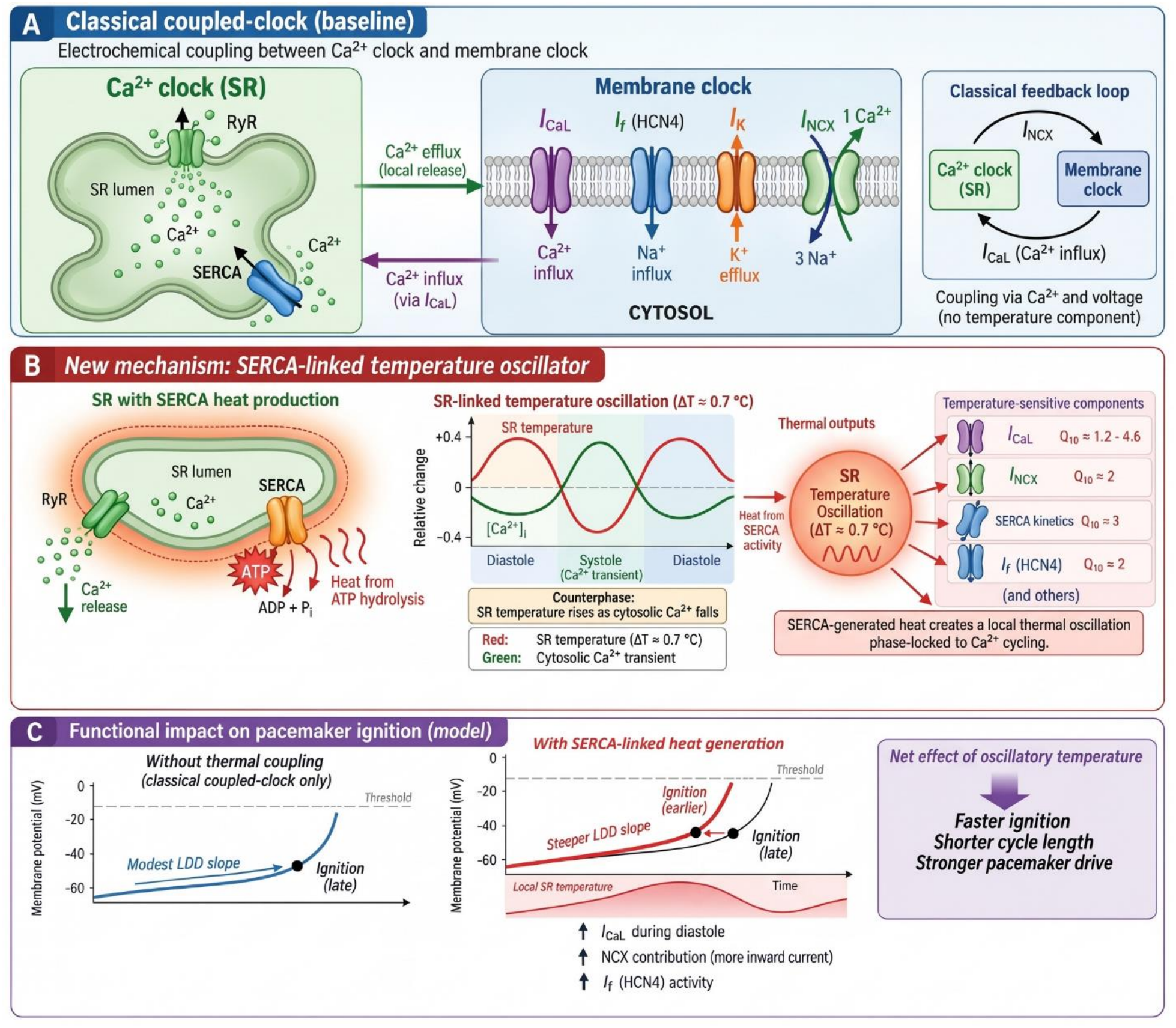
Schematic illustrating a proposed beat-to-beat signaling mechanism coupling calcium clock and membrane clock in pacemaker cells via local thermogenesis by SERCA. **A**: The classical coupled-clock mechanism via NCX activation translating intracellular calcium oscillations into respective membrane potential oscillations (19). B: Proposed mechanism based on SERCA-linked temperature oscillator. C: Functional impact on pacemaker ignition, resulting in shortening of AP cycle length (LDD stands for Late Diastolic Depolarization).

SERCA is indeed a plausible source of this thermal signal. SERCA consumes ATP to pump calcium from the cytosol into the SR, but its thermodynamic efficiency is limited, and a substantial fraction of ATP hydrolysis energy can be dissipated as heat (4,8). Under conditions in which ATP hydrolysis is partially uncoupled from net calcium transport, SERCA can become especially thermogenic. SERCA-dependent heat production is well established in skeletal muscle thermogenesis and has been implicated in single-cell thermal responses after calcium elevation (7,9,12). In SAN cells, SERCA is not continuously engaged at a constant rate; rather, it is rhythmically activated by each calcium transient fulfilling the requirement for SR calcium refilling. This rhythmic activity provides a natural mechanism for phase-locked heat production during the pacemaker cycle.

The observed timing of the thermal signal is consistent with this interpretation. With the inverse mapping from SERCA uptake, the derived temperature waveform peaked approximately in the middle of diastolic depolarization (Figure 5), when INCX is reversing its trend from decreasing to increasing (in absolute value), defined as AP ignition onset (3), i.e. at the critical timing during diastolic depolarization when the described positive feedback is formed for robust AP initiation. This phase relationship resembles recent skeletal-muscle observations in which heat production was maintained during relaxation and was strongly suppressed by SERCA inhibition (12).

Inhibition of SERCA function with thapsigargin and CPA attenuated thermal oscillations, consistent with SERCA-linked heat production contributing to pacemaker signaling. The isoproterenol and FCCP experiments provide additional context. Isoproterenol increased SR-linked temperature, as expected from enhanced calcium cycling, increased SERCA activity after phospholamban phosphorylation, and increased energetic demand. Mitochondrial respiration may also increase during beta-adrenergic stimulation, contributing to the basal or stimulus-enhanced thermal signal in mitochondria-SR microdomains. FCCP produced a large SR-linked thermal response, but this occurred under severe mitochondrial perturbation and was accompanied by loss of cellular homeostasis with longer exposure. Thus, FCCP experiments demonstrate that SR-targeted ERthermAC can detect a response to mitochondrial uncoupling, indicating that mitochondrial heat could also contribute to SR-linked temperature during normal pacemaking.

Intracellular thermometry remains technically challenging. Several studies have reported local temperature differences of several degrees Celsius within living cells, whereas physical analyses argue that large, stable intracellular temperature gradients should dissipate rapidly unless supported by unrealistically high local power densities (16,17). A recent report described intracellular temperature differences of approximately 1°C between locations in cancer cells (33). This debate is directly relevant to the present work. Our main physiological observation is an oscillatory SR-linked signal associated with spontaneous calcium cycling, with temperature rising during diastole and an excursion of approximately 0.7°C.

The functional significance of the measured oscillation depends on whether temperature-sensitive molecular targets can respond on the relevant time scale and at the relevant location. Our I_CaL_ measurements showed a high variability of temperature sensitivity, with Q_10_ reaching up to 4.57. Based on Prefuse force -directed map, SERCA and RyR showed the strongest association to the L-type calcium channel in the heart among all other proteins in previous studies (see extended data Figure 3 in (34)). Because I_CaL_ participates in diastolic depolarization (especially the current generated by Cav1.3 isoform (2)) and action-potential ignition (3), even a modest local temperature increase in a phase-dependent manner can shift the ignition balance towards earlier and stronger activation.

Previous studies showed that even small periodic signals can substantially enhance SAN pacemaker-cell function during entrainment (35) or within the cell’s intrinsic resonance-frequency range (36). Numerical model simulations showed that during diastolic depolarization temperature-sensitive I_CaL_, together with I_NCX_ activation and I_Kr_ deactivation, was the largest contributor to thermal acceleration of action-potential ignition (Figure 6). This provides a mechanistic bridge for clock coupling: SERCA-linked heat production in the calcium clock alters membrane-clock function (Figure 8). The greater high-Q_10_ AP output under oscillating temperature than under its matched constant input in the eligible sampled transition-region comparisons (Figure 7C,D) is consistent with phase-dependent AP ignition during diastolic depolarization.

Recent work identifying HCN4 as a heat-sensitive determinant of heart-rate responses to externally applied heat provides an important broader context (18). That study addressed heat sensing by HCN4 during changes in environmental or bulk temperature. The mechanism proposed here is different: it involves an endogenous, oscillatory, SR-linked thermal signal generated during each pacemaker cycle. Nevertheless, both concepts support the broader idea that temperature-sensitive ion-channel behavior can be an active contributor to pacemaker regulation. Relatively weak temperature sensitivity in calcium-spark measurements motivates the RyR modeling approximation (22); temperature-independent proton tunneling at its calcium-binding site remains a proposed computational mechanism (preprint (23)).

In conclusion, our findings suggest that SERCA-linked oscillatory heat production provides a thermal feedback pathway within the SAN coupled-clock system (Figure 8). In this new model, the calcium clock influences the membrane clock not only through established electrochemical coupling via calcium-sensitive ion channels and transporters such as well-described activation of forward mode NCX by LCRs, but also through local rhythmic heat production by SERCA that, in turn, modulates temperature-sensitive membrane-clock components.

Spontaneous action potentials generated by SAN pacemaker cells initiate each heartbeat, and stable SAN automaticity is therefore essential for normal cardiac rhythm. Sinus node dysfunction remains a major clinical problem, especially in older individuals (37). Our transition-region sensitivity analysis (Figure 7) demonstrated beneficial effects of our new thermobiophysical signaling that (i) permit firing in control-non-firing parameter regimes during 30–60 s and (ii) enhance AP firing rate. Both beneficial effects were found in the parameter range, simulating conditions of disease and aging when expression of L-type calcium current decreases (38,39) (reduced g_CaL_ in our model) and protein phosphorylation declines (40) (reduced P_up_ in our model). Thus, thermobiophysical signaling together with other mechanisms protecting from bradycardia, such as stochastic resonance (36), may therefore identify new strategies to preserve and restore normal SAN function.

### LIMITATIONS

Our numerical model does not include mechanisms of intracellular heat production by SERCA, diffusion, or a local SR-to-channel temperature gradient and the effect of heat was space-averaged. Taking into account local strong interactions within a close proximity of SERCA and ion channels, more precise, local interactions deserve future investigation both experimentally and numerically. Some newer components discovered in SAN (but not integrated in SAN cell models, yet) such as Ca-activated K channels, store-operated calcium entry channels, mechanosensitive channels, and TRPM4 were not investigated in this paper. TRPM4 identified in SAN cells (41) warrants particular attention in future studies of pacemaker temperature regulation. Because it is calcium-activated, TRPM4 is positioned to participate in clock coupling while also exhibiting steep thermal sensitivity, with inside-out patch recordings demonstrating a Q_10_ of 8.5 for TRPM4 current amplitude (42). Collectively, these dual properties suggest that TRPM4 could act as a dedicated thermosensor within the SAN coupled-clock system.

In experiments with SERCA inhibition, the perturbations also likely alter SR calcium load, cytosolic calcium cycling, spontaneous beating, ATP consumption, and cellular homeostasis; therefore, our pharmacological experiments support the idea of SERCA as a key component of heat production phase-linked to AP cycling, but do not exclude that other calcium-dependent heat production mechanisms can be involved.

## DATA AND CODE AVAILABILITY

Experimental data associated with this study will be made available in Harvard Dataverse at https://doi.org/10.7910/DVN/9OV4YZ. The computer code for our SAN cell model will be made available at GitHub https://github.com/victoramaltsev/SANC-model-temperature and represents a Windows-based desktop program built in Delphi computer language with Graphical User Interface (using the Visual Component Library) that implements all simulations performed in the study; its GUI is shown and explained in Figure S2.

## AUTHOR CONTRIBUTIONS

E.K.: study design, analytical tools, optical experiments, data analysis, manuscript preparation. A.O. and I.H.: electrophysiology and data analysis. E.G.L.: study design and manuscript preparation. V.A.M.: study design, developing temperature-sensitive SAN cell model, program code, performing numerical model investigation, supervision, and manuscript preparation.

## DECLARATION OF INTERESTS

The authors have no financial interests or conflicts of interest to declare.

## ACKNOWLEDGMENTS

This research was supported by the Intramural Research Program of the National Institutes of Health (NIH). The contributions of the NIH authors are considered Works of the United States Government. The findings and conclusions presented in this paper are those of the authors and do not necessarily reflect the views of the NIH or the U.S. Department of Health and Human Services.

## DECLARATION OF GENERATIVE AI AND AI-ASSISTED TECHNOLOGIES IN THE MANUSCRIPT PREPARATION PROCESS

During the preparation of this work, the authors used ChatGPT (OpenAI, GPT-6.1 Sol) to review the numerical model code. After using this tool, the authors verified and tested all code modifications and take full responsibility for the content of the publication. The conceptual framework and scientific design of Figure 8 (Schematic) were created by the authors, while base visual elements were generated using Google Gemini (Nano Banana 3), followed by manual labeling, layout refinement, and scientific verification by the authors.

## SUPPLEMENTAL FIGURES AND TABLES

**Figure S1.**
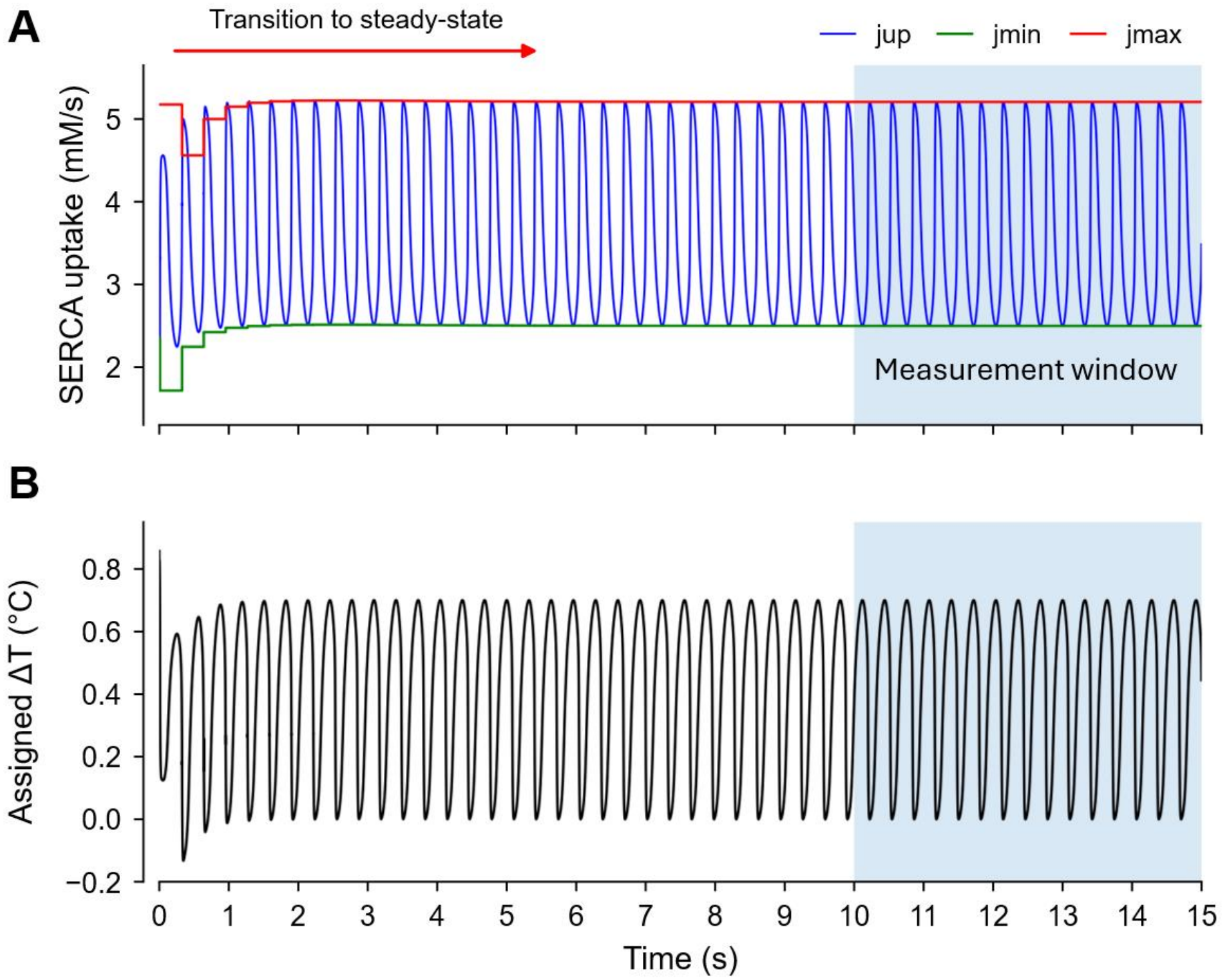
Cycle-wise SERCA-uptake normalization and assigned temperature during a representative 15-s model simulation. (A) SERCA uptake j_up_ (blue) with the retained cycle-normalization bounds j_min_ (green) and j_max_ (red). All nine temperature-sensitive components were included, with Q_10_=4.57 for gCaL. At each upward 0-mV AP crossing, the preceding cycle’s uptake extrema supplied the bounds for the subsequent cycle; these bounds were retained between crossings. The heat driver was H(t) = 1 -[j_up_(t) -j_min_]/[j_max_ - j_min_]. (B) Temperature increment ΔT(t) = 0.7°C × H(t) over 0–15 s from the same run as panel A, starting from the original model state-variable initial values and the precise normalization seeds specified in Methods. The nominal temperature scale is 0.7°C; transient excursions reflect the evolving uptake and retained normalization bounds. The uptake-normalization seeds (initial values) in this simulation were j_min_ = 0.002349525548 mM/ms and j_max_ = 0.005174754174 mM/ms. The red arrow indicates the transition to steady-state, and light-blue shading marks the 10–15-s measurement window in both panels.

**Figure S2.**
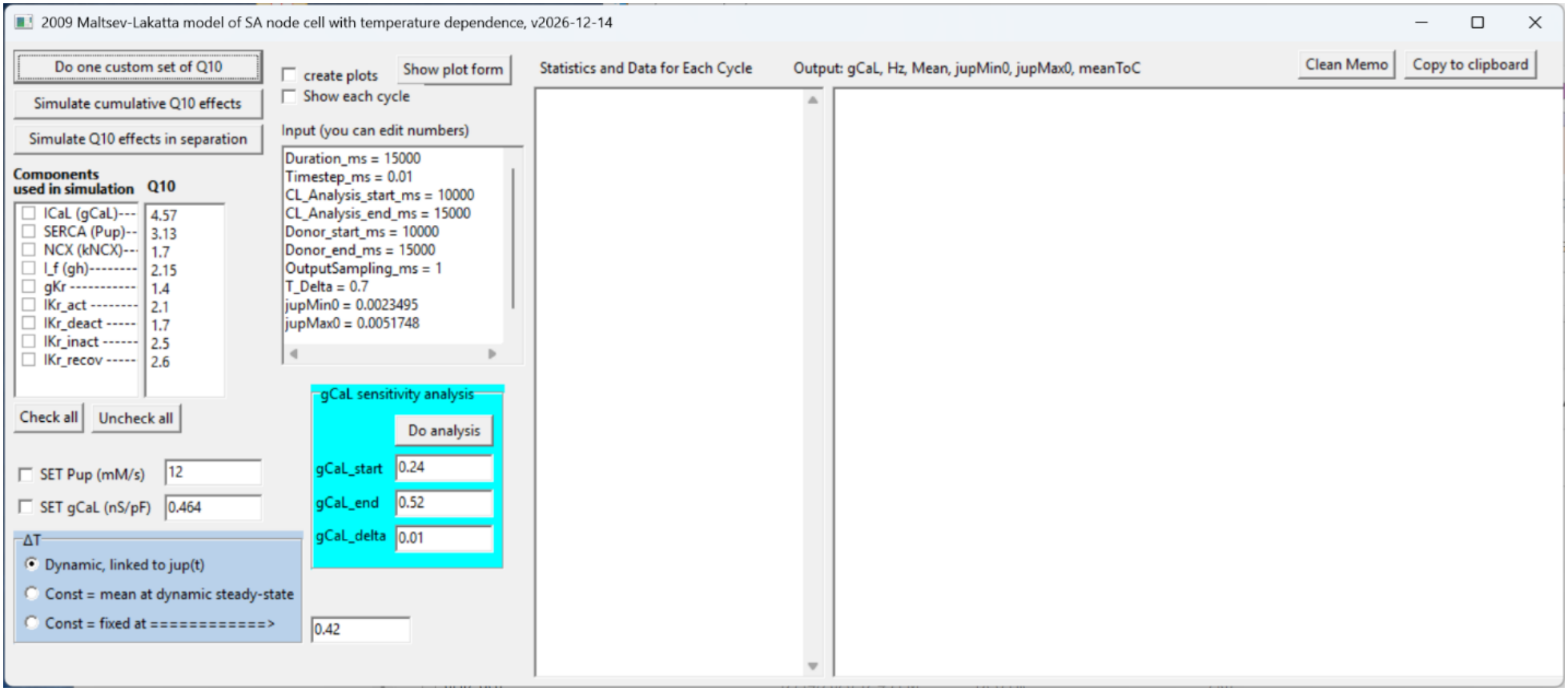
Graphical User Interface (GUI) in our new software program used to explore temperature dependence of the 2009 Maltsev-Lakatta model. The elements of the program include execution buttons, checkboxes, text entries, ΔT group box, and 2 output text windows. The GUI elements are organized locally in a convenient and intuitive order to easily and quickly reproduce all simulations of our study and perform new customized simulations within this mainframe. Labels and descriptions on the buttons explicitly explain their purpose. Input parameter window sets simulation duration, analysis start, output sampling, temperature range, and initial uptake-normalization seeds (j_min_, j_max_) used to calculate the heat driver H(t), distinct from the cell-state initial values. The existing input window accepts the precise seeds specified in Methods. CheckListBox sets a combination of temperature-sensitive components in each simulation. Editable text window attached to the CheckListBox gives the respective Q_10_ values. The program allows the user to set P_up_ and g_CaL_ different from original Maltsev-Lakatta model and to perform a g_CaL_ sensitivity analysis in a given range of g_CaL_ with specified increment. The ΔT group box gives the choice to perform simulations 1) with dynamic adjustment of j_min_ and j_max_, setting a nominal temperature-increment scale ΔT above the 37°C reference; 2) a dynamic donor run followed, when eligible (i.e. when donor generates AP firing), by a constant-temperature receiver restarted from the original initial values, using the actual assigned-temperature mean over the last complete donor interval in the specified calibration window; 3) with a fixed temperature offset above 37°C with no oscillations. Text windows in the middle and the right display simulation results. “Show plot form” button together with checkbox “create plots” gives access to interactive window with generated plots of V_m_(t), j_up_(t), ΔT(t), I_CaL_(t), I_NCX_(t), I_f(t), I_Kr_(t), Ca_sub_(t), and j_min_ and j_max_ (found in each cycle dynamically during each simulation). The Delphi source and configurations is available at GitHub https://github.com/victoramaltsev/SANC-model-temperature.

**Figure S3.**
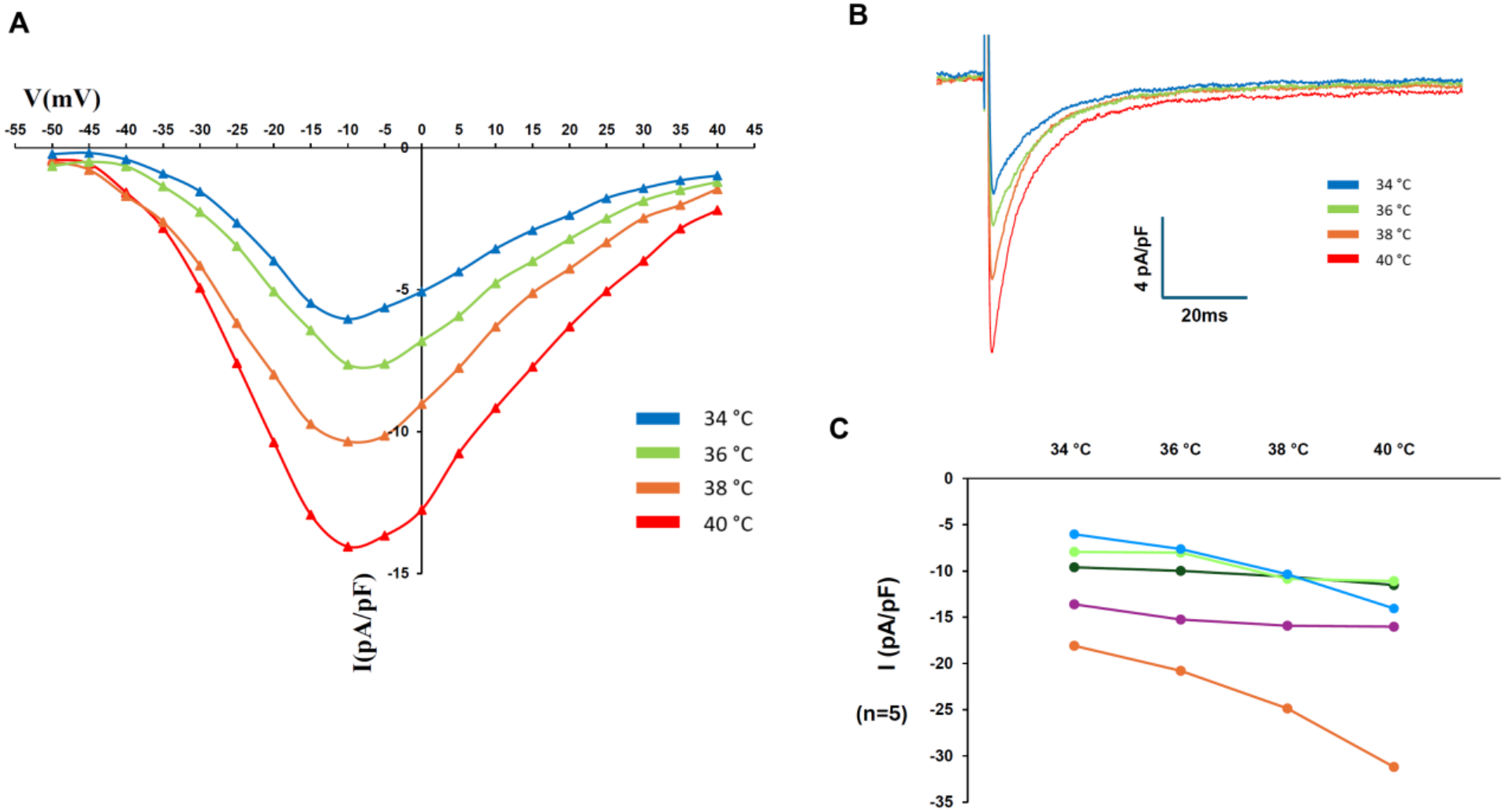
Temperature sensitivity of L-type calcium current in rabbit SAN cells. (A) current-voltage relationships for L-type calcium current recorded at 34, 36, 38, and 40°C. (B) representative I_CaL_ traces recorded at -15 mV. Q_10_ analysis yielded Q_10_ = 4.14 (Cell #2 in Table S1). (C) The trajectories of maximum L-type calcium current at 34, 36, 38 and 40°C in each tested cell (n=5).

**Figure S4.**
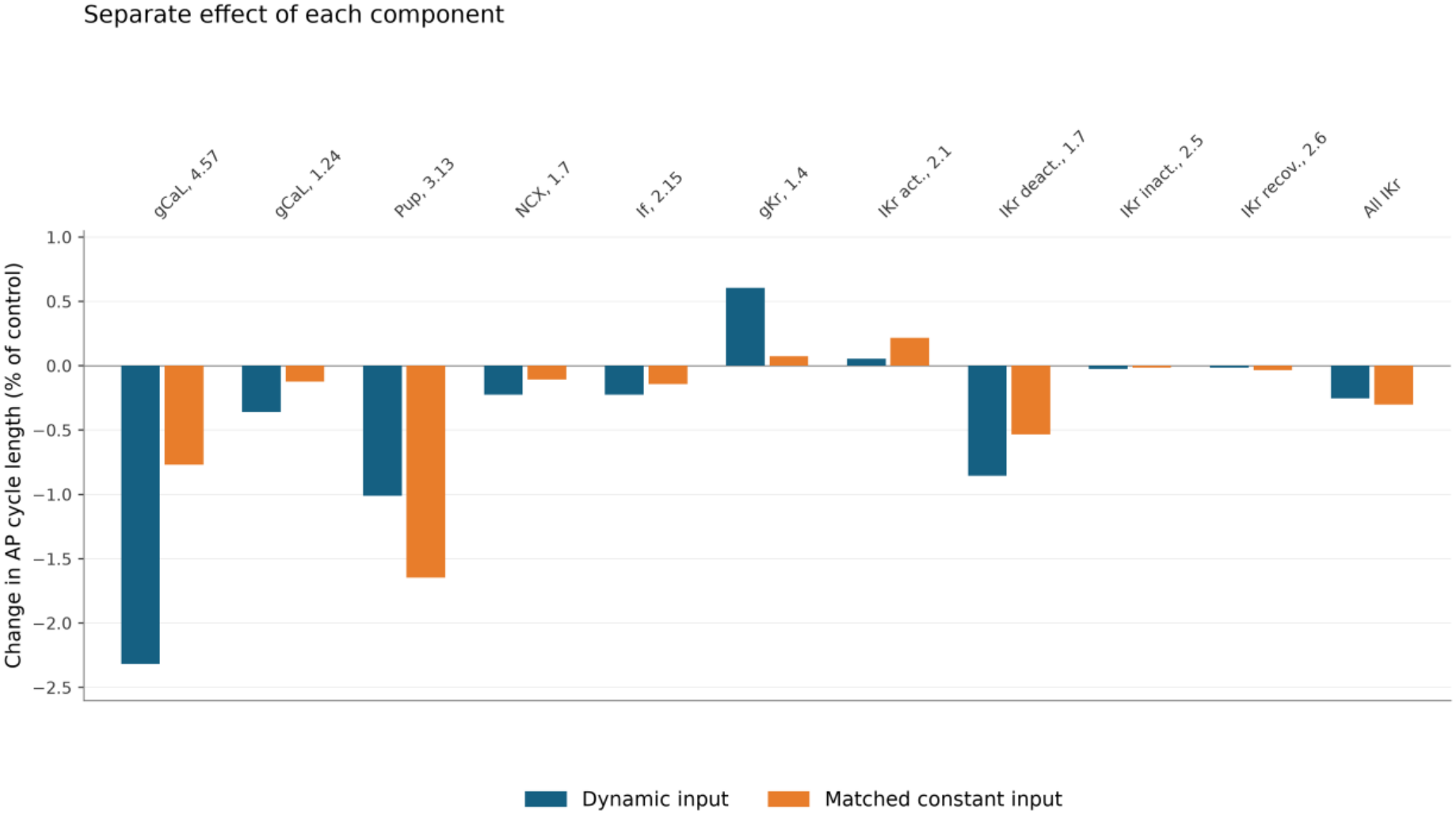
Importance of temperature oscillations vs. changes in mean temperature. Thermal effects of each component expressed as change in AP cycle length relative to control (%). Dynamic-input bars reproduce the corresponding values in Figure 5D. Orange bars coupled to the blue bars show results of additional simulations at same conditions, except that the oscillatory input was replaced by its matched constant assigned-temperature mean, calculated over the last complete donor firing interval in the specified late calibration window; donors without a complete interval have no matched comparison.

**Table S1.** Experimentally measured Q_10_ **for I_CaL_ in individual cells.** I_CaL_ maximum peak current density (pA/pF) in 5 cells at different temperatures (shown in parentheses) and respective calculated values of Q_10_ factors in each cell using all data over the entire range of temperatures in that cell and only in the physiologically relevant range of 36°C to 38°C, used in our numerical modeling. Q_10_ calculations were performed as follows. All-data Q_10_ = EXP(10 * slope). The slope is fitted to four natural-log current magnitudes at 34, 36, 38 and 40 °C in each cell. Local Q_10_ = (abs(I_38_)/abs(I_36_))^(10/(38–36)). This estimates effective temperature sensitivity over the 36 to 38°C interval. Mean and sample SD summarize the five cell-specific Q_10_ values (n=5 cells).

| **Cell #** | I<sub>CaL</sub>**(34)** | I<sub>CaL</sub>**(36)** | I<sub>CaL</sub>**(38)** | I<sub>CaL</sub>**(40)** | **Capacitance (pF)** | Q<sub>10</sub>**:** | Q<sub>10</sub>**:** |
|  |  |  |  |  |  | **all data** | **36 to 38** |
|---|---|---|---|---|---|---|---|
| 1 | -18.0843 | -20.7938 | -24.8514 | -31.1851 | 94.39 | 2.475567 | 2.438283 |
| 2 | -6.0344 | -7.637 | -10.3501 | -14.0514 | 57.51 | 4.13651 | 4.572048 |
| 3 | -13.604 | -15.2527 | -15.926 | -16.0224 | 55.78 | 1.306095 | 1.241079 |
| 4 | -7.9399 | -8.023 | -10.8454 | -11.092 | 67.53 | 1.919753 | 4.51376 |
| 5 | -9.6027 | -9.9936 | -10.6086 | -11.5163 | 46.4 | 1.353161 | 1.347942 |
| Mean |  |  |  |  |  | 2.2382172 | 2.8226224 |
| Sample SD |  |  |  |  |  | 1.16334064 | 1.63891090 |

**Table S2.** Temperature coefficients used in the numerical model.

| **Component/process** | **Model quantity scaled** | Q<sub>10</sub> **used** | **Source** |
|---|---|---|---|
| L-type calcium current (I<sub>CaL</sub>) | g<sub>CaL</sub> | Variable from 1.24 to 4.57, measured in this study | Study-derived effective peak-current-amplitude coefficient (reported in Table S1) |
| SERCA calcium uptake | P<sub>up</sub> | 3.13 | Porcine cardiac SR microsome uptake (43) |
| sodium/calcium exchanger (NCX) | k<sub>NCX</sub> | 1.70 | Bovine cardiac sarcolemmal-vesicle exchange activity, 25-37°C (44) |
| Hyperpolarization-activated current (I_f) | g<sub>h</sub> | 2.15 | Native mouse SAN steady-state I<sub>f</sub> at -60 mV (18) |
| I<sub>Kr</sub> fully activated conductance | g<sub>Kr</sub> | 1.4 | Human hERG/CHO value (24) |
| I<sub>Kr</sub> activation (gate increase) | 1/tau for paF and paS increasing | 2.1 | Human hERG/CHO value (24) |
| I<sub>Kr</sub> deactivation (gate decrease) | 1/tau for paF and paS decreasing | 1.7 | Human hERG/CHO value (24) |
| I<sub>Kr</sub> inactivation (gate decrease) | 1/tau for pi availability decreasing | 2.5 | Human hERG/CHO value (24) |
| I<sub>Kr</sub> recovery from inactivation (gate increase) | 1/tau for pi availability increasing | 2.6 | Human hERG/CHO value (24) |
| All other model terms | not scaled | 1.0 | Original Maltsev-Lakatta model (19) equations retained |

## Notes

https://doi.org/10.7910/DVN/9OV4YZ

https://github.com/victoramaltsev/SANC-model-temperature

### Competing Interest Statement

The authors have declared no competing interest.

### Summary of Updates

- Expanded numerical analyses: Added finer parameter sampling near firing thresholds and longer simulations. - Refined oscillatory-versus-constant temperature comparisons: Defined cycle-based temperature matching and restricted matched controls to oscillating donor models,. - Clarified temperature normalization, initialization and IKr temperature scaling; updated simulation figures. - Revised the Discussion, figure legends and references to sharpen the proposed role of thermal feedback within the coupled-clock framework. - Revised schematic (Figure 8): Improved illustration of the idea of earlier action potential ignition with temperature regulation in panel C

